# Single-gene immune receptors confer made-to-order plant disease resistance

**DOI:** 10.64898/2026.12.01.770624

**Authors:** Juan Martin Azcue, Andres Posbeyikian, AmirAli Toghani, Bing-Jen Chiang, Mark Youles, Daniel Lüdke, Yuxuan Xi, Sophien Kamoun, Yu Sugihara

## Abstract

Engineering plant intracellular immune receptors with custom binding domains offers a route to made-to-order crop disease resistance. However, existing fusions rely on receptor pairs: a sensor detecting pathogen effectors and a compatible helper executing immunity. We combined AlphaFold 3 modeling with functional screening to discover SOLO1, a conserved grass nucleotide-binding leucine-rich repeat (NLR) clade with diverse integrated domains. SOLO1 can trigger cell death in a divergent eudicot without a partner NLR. Swapping its integrated domain for binders targeting a fluorescent protein or fungal effector yielded new-to-nature receptors conferring ligand-specific immunity and pathogen resistance. Thus, SOLO1 likely acts as a singleton that can sense effectors and execute immune cell death, extending the integrated domain model beyond receptor pairs and guiding discovery of crop-native single-gene scaffolds.

**One-sentence summary:** Structure-guided screening uncovers autonomous grass immune receptors that can be retargeted against plant pathogens.

## Introduction

Nucleotide-binding leucine-rich repeat (NLR) proteins contribute to innate immunity across diverse branches of life (*1–3*). In plants, intracellular NLR receptors recognize pathogen proteins called effectors, either directly or through their effects on host proteins, and activate immune responses (*4*, *5*). Upon activation, some plant NLRs assemble into oligomeric wheel-like complexes termed resistosomes, which mediate immune signaling and cell death (*6–12*). The very N-terminal α1 helices of coiled-coil NLR (CC-NLR) resistosomes assemble into funnel-shaped structures that form membrane channels critical for immune activation (*6*, *12*, *13*). Engineering NLRs to recognize new pathogens offers a route to expanded disease resistance specificities, but requires receptors that activate immunity only when their targets are present (*14–21*).

Pathogen recognition and immune activation can be combined in a single plant NLR receptor; however, throughout evolution these activities have partitioned among distinct NLRs through subfunctionalization. In such paired and networked systems, sensor NLRs detect pathogen effectors whereas helper NLRs execute immune responses (*3*, *22*, *23*). A subset of NLR proteins carry unconventional domains known as integrated domains (IDs). These receptors, termed NLR-IDs, are thought to act as sensors, with their IDs serving as decoys that mediate effector perception (*24–27*). In the rice Pik pair, the sensor Pik-1 carries an integrated heavy metal–associated (HMA) domain and requires the helper Pik-2 for immune activation (*28–31*). Swapping the HMA domain of Pik-1 with other recognition modules, including host-derived HMA domains, nanobodies or computationally designed binders, has enabled engineering of made-to-order specificities (*14–16*, *18*, *20*, *21*). The engineered receptors nonetheless depend on compatible sensor–helper combinations, can exhibit effector-independent activation (autoactivity), and must be introduced as a two-gene transgenic cassette in crops other than rice (*14–16*, *18*).

Pik-1 is the only NLR-ID scaffold shown to be engineerable with structurally distinct recognition domains, and whether other NLR-IDs can accommodate novel recognition modules to trigger immunity remains largely unexplored. Expanding the set of NLR scaffolds would ease constraints on domain engineering because scaffolds differ in which recognition modules they can tolerate, how readily they become autoactive after a domain swap, and what they require to function in a given crop. In particular, autonomous NLR-IDs that both sense pathogen effectors and execute immunity could simplify engineering and deployment, requiring modification or transfer of only a single gene.

AlphaFold 3 can predict activated singleton and helper NLR resistosome architectures with high confidence, whereas oligomeric models of sensor NLRs, including those with integrated domains, generally have lower confidence (*32*, *33*). We reasoned that AlphaFold 3 can be used as a screening tool to reveal candidate NLR-IDs that model confidently as resistosomes and, therefore, function as autonomous single-gene receptors. To achieve this, we developed a framework that combines AlphaFold 3-guided screening with *in planta* immunoassays to identify candidate autonomous NLR-IDs. This revealed SOLO1, a conserved grass NLR clade with diverse C-terminal integrated domains. Autoactive mutants of SOLO1 homologs can trigger immune cell death responses when transferred as single genes to the eudicot plant *Nicotiana benthamiana*. We swapped the native DUF761 domain of SOLO1 from the wild wheat relative *Aegilops tauschii* with binders that target the green fluorescent protein (GFP) (*34*) or the PWL2 effector from the blast fungus *Magnaporthe oryzae* (*21*, *35*). The resulting engineered receptors conferred ligand-specific immunity, and the GFP-binding receptor conferred resistance to potato virus X (PVX) expressing GFP. Because this solo receptor gene discovery framework can reveal scaffolds from diverse plant genomes, it has the potential to accelerate disease resistance engineering and deployment in crops through both transgenic and crop-native approaches (fig. S1). In addition, SOLO1 extends the integrated domain model beyond paired NLRs by acting as both the ligand sensor and the executor of cell death.

## Results

### AlphaFold 3 reveals candidate NLR-IDs with resistosome-like features

We surveyed a previously assembled collection of proteomes from 180 phylogenetically diverse plant species to identify NLR-IDs (*36*). This revealed 113,684 NLR sequences, including 693 coiled-coil (CC) NLRs with C-terminal integrated domains (IDs). After filtering and removing redundancy, we retained 296 representative NLR-IDs and used AlphaFold 3 to model the region from the N terminus to the end of the NB-ARC domain of each receptor as a hexamer in triplicate, with 50 oleic acid molecules as a membrane proxy, as previously reported (*7*, *32*) (Fig. 1A and table S1). We used NbNRC2a as a reference for a canonical hexameric NLR resistosome, as its experimentally determined cryo-EM structure closely agrees with the corresponding AlphaFold 3 prediction (*7*). The candidate set also included members of three clades containing known sensor NLRs that require helper NLRs for immune activation (*3*, *25*). These clades (Pii-2, NRC-S, and Pia-2/MIC1) served as internal comparators. We ranked the models using two metrics: ipTM, which estimates confidence in the predicted relative arrangement of protomers, and D_APEX_, which measures the average distance between protomer N termini as a proxy for the geometry of the resistosome apex (*37*) (Fig. 1B and table S1). We combined the two metric ranks using weights of 0.70 for ipTM and 0.30 for D_APEX_. The composite ranking highlighted NLR-ID candidates with predicted resistosome-like architectures (Fig. 1, B and C; fig. S2). In contrast, members of the three sensor NLR-ID clades generally ranked lower, consistent with previous reports that AlphaFold 3-based structural modeling can distinguish sensor from helper NLRs (*32*, *33*). These predictions raised the possibility that some NLR-IDs could assemble into functional oligomers and trigger cell death without a partner NLR. We therefore selected 34 candidates for functional analysis, including the nine highest-ranked NLR-IDs and 25 additional candidates (table S1).

**Fig. 1.**
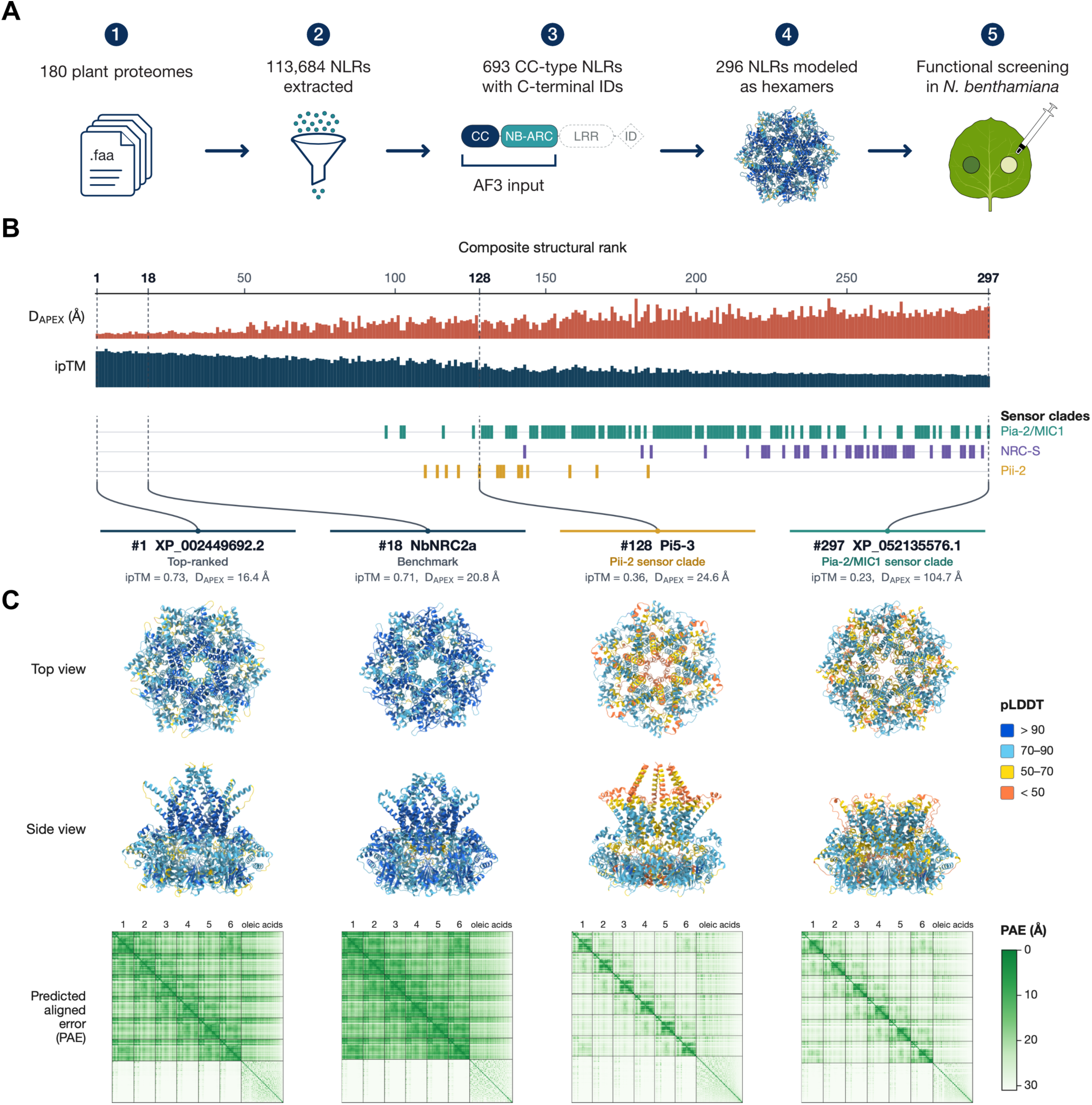
AlphaFold 3 reveals candidate NLR-IDs with resistosome-like features. **(A)** Structure-guided discovery workflow. A total of 113,684 NLRs were extracted from the proteomes of 180 plant species (*36*), of which 693 were coiled-coil (CC) NLRs carrying a candidate C-terminal integrated domain (ID). Redundancy was removed by clustering at 95% sequence identity, and 296 representative NLR-IDs were modeled in triplicate as a hexamer using AlphaFold 3, from the N terminus to the end of the NB-ARC domain, with 50 oleic acid molecules as a membrane proxy. High-ranking candidates were tested by transient expression in *Nicotiana benthamiana*. **(B)** Structural ranking of 297 proteins, comprising 296 NLR-IDs and the helper NLR NbNRC2a. NbNRC2a, experimentally shown to form a hexameric resistosome (*7*), was analyzed using the same AlphaFold 3 modeling and scoring pipeline and served as a benchmark. The ipTM and D_APEX_ scores were calculated from three AlphaFold 3 predictions for each NLR-ID before ranking. The composite ranking score was calculated as 0.70 × ipTM rank (higher ipTM is better) + 0.30 × D_APEX_ rank (lower D_APEX_ is better), with lower composite scores indicating higher ranks. Red bars show the average distance between protomer N termini at the predicted resistosome apex (D_APEX_), and navy bars show ipTM. The positions of members of the Pii-2, NRC-S, and Pia-2/MIC1 sensor clades are indicated below, and dashed vertical lines mark the four representative entries shown in (C). All scores and ranks are given in table S1. **(C)** Representative AlphaFold 3 hexamer predictions across the structural ranking: the top-ranked candidate (#1, XP_002449692.2), the helper benchmark (#18, NbNRC2a), a member of the Pii-2 sensor clade (Pi5-3; #128, XP_015612169.1), and the lowest-ranked entry in the Pia-2/MIC1 sensor clade (#297, XP_052135576.1). Composite ranking ipTM and D_APEX_ values from table S1 are indicated above each column. Top and side views of a representative hexamer model (top-ranked model from replicate 1; oleic acid molecules omitted for clarity) were visualized in ChimeraX (*41*) and colored by per-residue predicted local distance difference test (pLDDT). Corresponding predicted aligned error (PAE) matrices are shown below for the six protein chains and the 50 oleic acid molecules, with darker green indicating lower expected position error.

### A conserved grass NLR-ID clade can trigger immune cell death in a eudicot plant without a partner NLR

Mutations in the conserved MHD motif of the NB-ARC domain can render NLRs autoactive, triggering cell death in the absence of pathogen effectors (*38*, *39*). We tested wild-type and MHD-motif aspartate-to-valine (DV) variants of 34 NLR-ID candidates individually by transient expression in *Nicotiana benthamiana* leaves (Fig. 2A and fig. S3). Eleven candidates triggered cell death (fig. S3), whereas the remaining 23 did not trigger visible cell death (Fig. 2A and table S1). Notably, the two highest-ranked NLR-IDs, from *Sorghum bicolor* and *Aegilops tauschii*, both showed DV-dependent cell death (Fig. 2A and fig. S3). These receptors belonged to a conserved grass NLR clade, which we named SOLO1 (from *solo*, meaning “alone” or “on its own”) (Fig. 2A and fig. S4). This clade was distinct from the previously characterized Pii-2, NRC-S, and Pia-2/MIC1 sensor NLR-ID clades (Fig. 2A and fig. S4). To examine whether this activity was conserved among SOLO1 homologs, we tested four additional homologs alongside the two highest-ranked receptors, yielding six SOLO1 NLRs from five grass species carrying HMA, PB1, Nudix, or DUF761 IDs (Fig. 2B and figs. S5 and S6). All six DV variants triggered cell death when expressed individually in the distantly related eudicot *N. benthamiana* (Fig. 2B). Cell-death scores were significantly higher for each DV variant than for its corresponding wild-type receptor (Mann–Whitney U tests; fig. S7, and tables S2 and S3). Together, these findings demonstrate that grass-derived SOLO1 receptors can trigger cell death in a eudicot host without coexpression of a partner NLR.

**Fig. 2.**
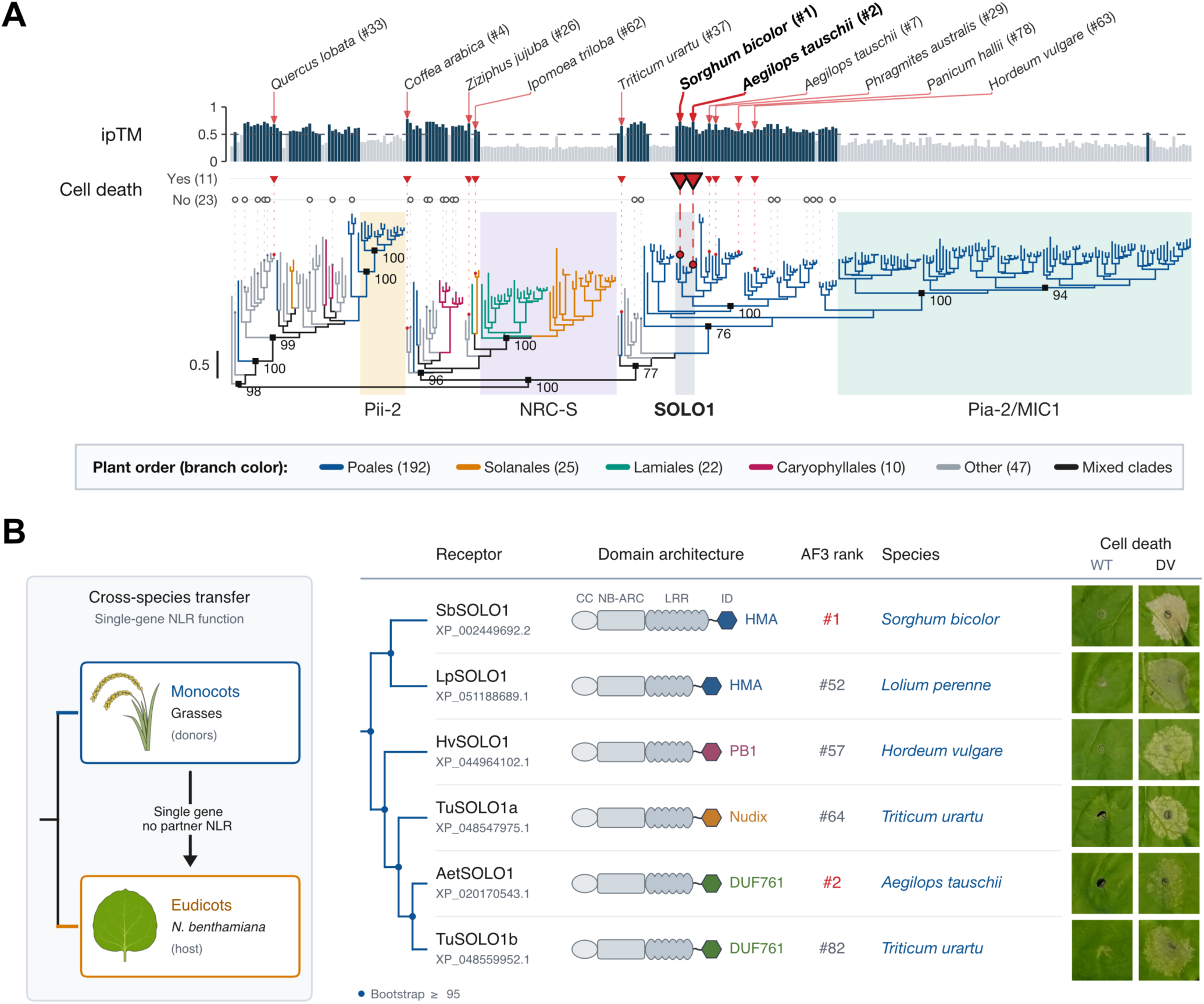
A conserved grass NLR-ID clade can trigger immune cell death in a eudicot plant without a partner NLR. **(A)** NB-ARC phylogeny of 296 NLR-IDs aligned with AlphaFold 3 ipTM values and cell-death phenotypes of 34 tested candidates, including the nine highest-ranked NLR-IDs. Red triangles indicate candidates that triggered cell death, whereas open circles indicate those that did not. Branch colors indicate plant orders, as shown in the legend. The SOLO1 clade and the Pii-2, NRC-S, and Pia-2/MIC1 sensor NLR-ID clades are highlighted. Selected branch-support values are shown. **(B)** Cross-species expression and functional characterization of six SOLO1 receptors from five grass species in the eudicot *Nicotiana benthamiana*. The receptor phylogeny, domain architectures, C-terminal IDs, and AlphaFold 3 ranks are shown alongside representative cell-death phenotypes of wild-type (WT) and MHD-motif aspartate-to-valine (DV) variants. Leaves were photographed 4 days after agroinfiltration. Gray circles indicate branches with bootstrap support ≥95.

### SOLO1 domain engineering confers new recognition specificities

The conservation of DV-induced cell-death activity despite diverse C-terminal IDs prompted us to investigate whether SOLO1 could accommodate alternative ligand-binding modules. We therefore replaced the C-terminal portion of the DUF761 region in the *A. tauschii* receptor AetSOLO1 with either Enhancer, a GFP-binding nanobody (*34*), or rice HIPP43, which binds the *M. oryzae* effector PWL2 (*21*, *35*). We tested a series of domain-replacement junctions, some of which resulted in autoactive receptors (fig. S8). We selected two AetSOLO1 constructs that respectively retain 14 and 5 residues of the native DUF761 region, hereafter termed SOLO1^Enh^ and SOLO1^HIPP43^, that triggered cell death only in the presence of their corresponding ligands (fig. S8). In *N. benthamiana*, SOLO1^Enh^ triggered cell death with GFP but not PWL2, whereas SOLO1^HIPP43^ responded to PWL2 but not GFP (Fig. 3A). Cell-death scores were significantly higher with the matched ligand than with the mismatched ligand for both receptors (Mann-Whitney U tests; Fig. 3B and tables S4 and S5). Previously described engineered Pik-1 receptors carrying the corresponding recognition modules (*14*, *21*) showed the same ligand specificity when coexpressed with a Pik-2 helper (Pikm-2 or Pikp-2) (Fig. 3A). In contrast, SOLO1^Enh^ and SOLO1^HIPP43^ triggered ligand-dependent cell death as single receptors, without a second NLR. We also introduced substitutions (L12E, L16E, and I20E; the EEE variant; fig. S9A) into the N-terminal α1 helix of both engineered receptors, based on mutations previously reported to abolish cell death in singleton and helper CC-NLRs (*13*). These substitutions abolished both ligand-dependent cell-death responses (fig. S9B), supporting an essential role for the α1 helix in SOLO1-mediated cell-death responses. Together, these findings establish SOLO1 as an engineerable NLR scaffold in which distinct ligand-binding modules can be coupled to cell-death activation within a single gene.

**Fig. 3.**
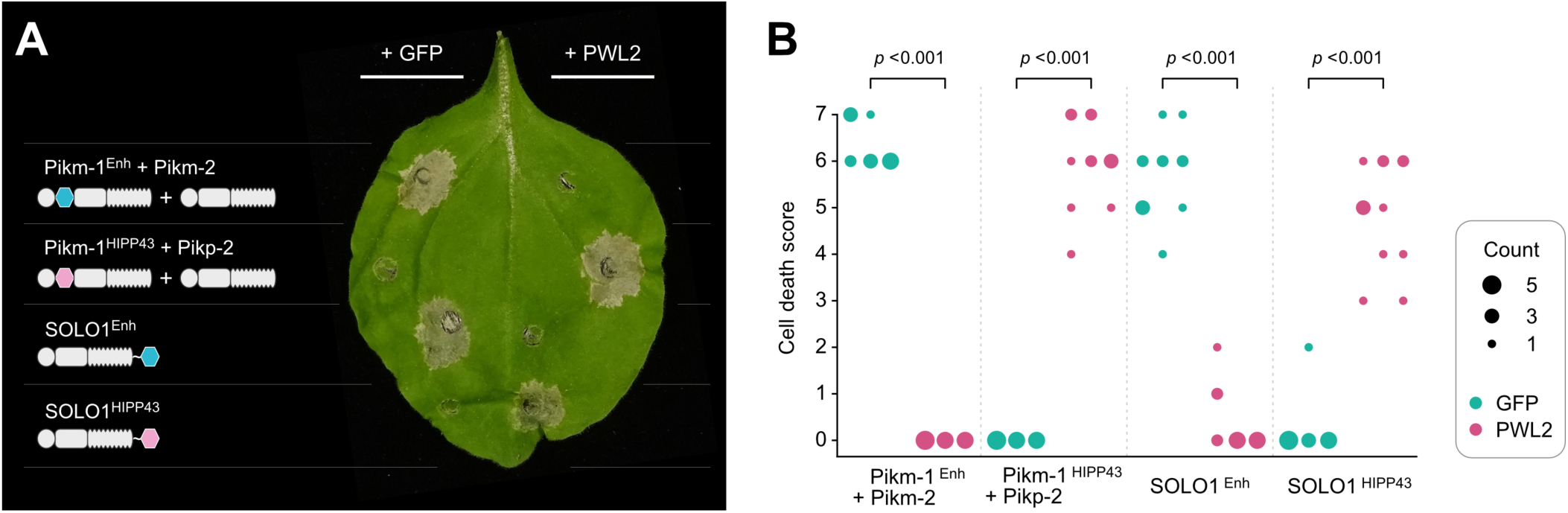
SOLO1 domain engineering confers new recognition specificities. (A) Representative *Nicotiana benthamiana* leaf expressing engineered SOLO1 or Pik receptors with GFP (left half) or PWL2 (right half). The C-terminal part of the native DUF761 region of SOLO1 from *Aegilops tauschii* was replaced with the GFP-binding Enhancer nanobody (SOLO1^Enh^) or rice HIPP43 (SOLO1^HIPP43^), which binds PWL2, an effector from the rice blast fungus *Magnaporthe oryzae*. Previously engineered Pik receptors, Pikm-1^Enh^ paired with Pikm-2 (*14*) and Pikm-1^HIPP43^ paired with Pikp-2 (*21*), served as controls for GFP- and PWL2-dependent cell death, respectively. The leaf was photographed 4 days after agroinfiltration. (B) Cell-death scores for the receptor–ligand combinations shown in (A). Three independent experiments performed on different batches of plants are shown separately for each receptor–ligand combination (*n* = 13 each). Point size indicates the number of samples with each score. *P* values are shown for the indicated matched comparisons. Conditions were compared with two-sided Mann-Whitney U tests, pooling observations across the three experiments (table S5). Individual scores are given in table S4.

### Engineered SOLO1 confers specific virus resistance

To test whether ligand-dependent SOLO1 activation could restrict viral infection, we co-infiltrated *N. benthamiana* leaves with *Agrobacterium* suspensions carrying receptor constructs and a potato virus X (PVX) vector expressing GFP or mCherry from a duplicated coat protein subgenomic promoter (Fig. 4). We measured GFP and mCherry fluorescence as proxies for PVX viral load, as previously described (*14*). Empty vector (EV) served as a baseline control, whereas wild-type AetSOLO1 (SOLO1^WT^) and SOLO1^HIPP43^ were included to assess whether resistance depends on the GFP-binding Enhancer domain. Rx, which recognizes the PVX coat protein (*40*), and the engineered Pikm-1^Enh^/Pikm-2 pair served as natural and engineered resistance controls, respectively (*14*). SOLO1^Enh^ significantly reduced PVX-GFP fluorescence relative to the EV negative control, SOLO1^WT^, and SOLO1^HIPP43^ (Wilcoxon signed-rank tests with Holm correction; Fig. 4, A and C; tables S6 and S7). In contrast, PVX-mCherry fluorescence did not differ significantly between SOLO1^Enh^ and EV, SOLO1^WT^, SOLO1^HIPP43^, or the engineered Pik pair, whereas Rx reduced fluorescence from both viruses, consistent with its recognition of the viral coat protein (Fig. 4, B and D; tables S6 and S7). Together, these results demonstrate that engineered SOLO1 can translate ligand recognition into antiviral resistance when the target ligand is expressed by the virus.

**Fig. 4.**
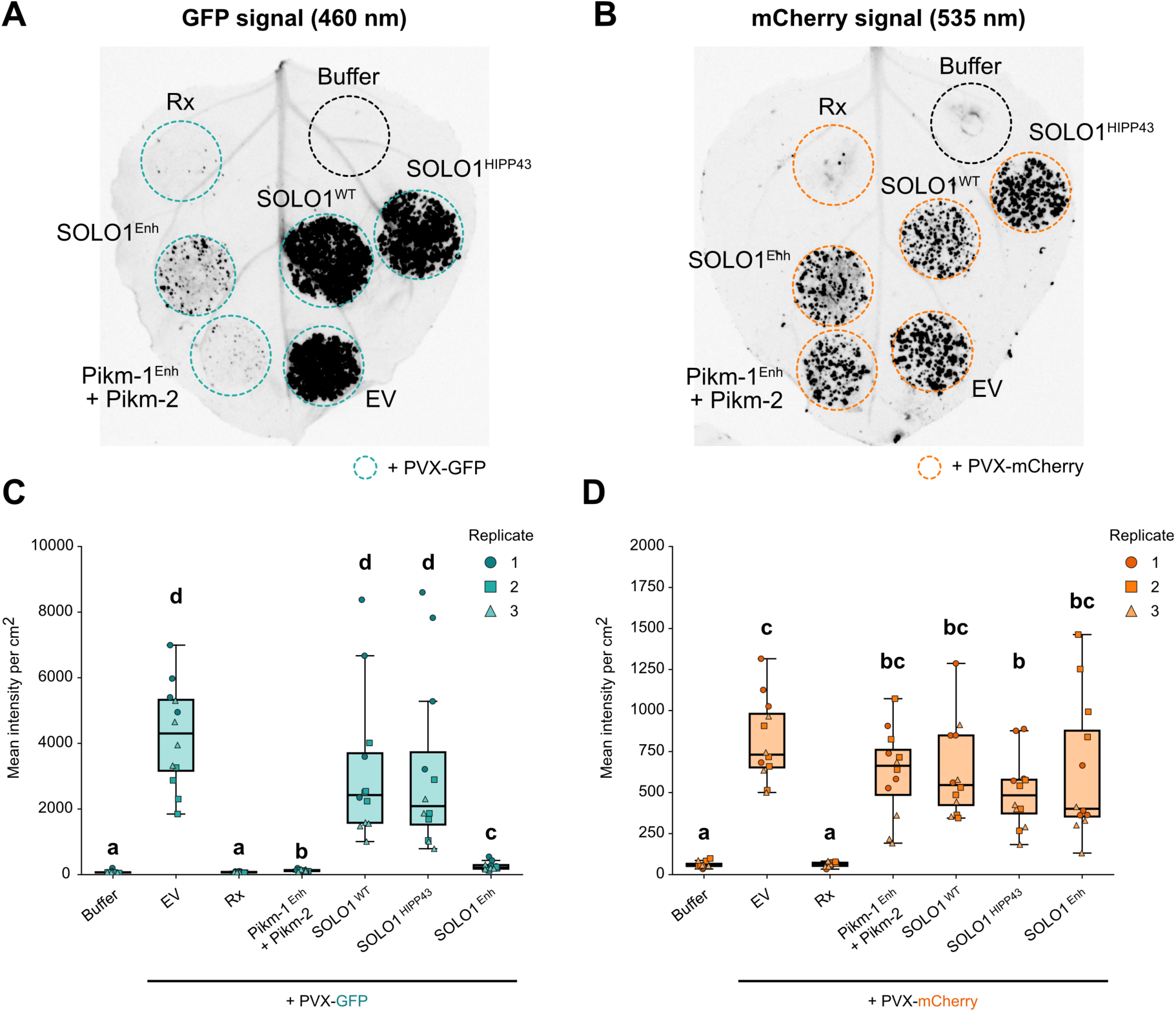
Engineered SOLO1 confers specific resistance to potato virus X (PVX). (A and B) Representative fluorescence images of *Nicotiana benthamiana* leaves inoculated with PVX expressing GFP (PVX-GFP; A) or mCherry (PVX-mCherry; B) in sectors expressing the indicated receptors or controls. For the empty-vector (EV) control, leaves were infiltrated with *Agrobacterium* carrying an empty expression vector. Images were acquired at 3 days post inoculation (dpi) using excitation wavelengths of 460 nm for GFP and 535 nm for mCherry. (C and D) Mean fluorescence intensity per square centimeter for PVX-GFP (C) and PVX-mCherry (D), quantified at 3 dpi. Different symbols denote three independent experiments (*n* = 12 leaves per treatment). GFP and mCherry data were analyzed separately using two-sided Wilcoxon signed-rank tests with measurements paired by leaf, and *P* values for all pairwise comparisons were adjusted using the Holm method (family-wise α = 0.05). Treatments that do not share a letter differ significantly. Individual measurements and statistical test results are given in tables S6 and S7, respectively. *Agrobacterium* suspensions carrying receptor constructs or empty vectors were infiltrated at OD_600_ = 0.5, whereas those carrying PVX vectors were infiltrated at OD_600_ = 0.001.

## Discussion and conclusion

By combining AlphaFold 3-based screening for resistosome-like architectures with functional assays, we discovered SOLO1, a conserved grass NLR clade with diverse C-terminal integrated domains. Autoactive SOLO1 variants triggered cell death in a distantly related eudicot without coexpression of a partner NLR. Together with the requirement for the N-terminal α1 helix in engineered SOLO1 receptors, these findings support a model in which SOLO1 acts as a singleton that can both sense effectors and execute immune cell death, extending the integrated domain model beyond receptor pairs (*24*, *25*). Retargeting SOLO1 with structurally distinct recognition modules shows that new disease resistance can be programmed within a single gene, while adjusting domain-replacement junctions eliminated autoactivity (fig. S8). Expanding the NLR bioengineering toolkit beyond the rice Pik pair (*14*, *16*, *18*) with autonomous scaffolds could increase the range of compatible recognition modules and simplify deployment across crops. Applying this structure-guided framework to crop NLRomes could uncover native single-gene scaffolds for use with synthetic binders or recognition modules from the same breeding gene pool, offering a route to made-to-order disease resistance through both transgenic and crop-native approaches (fig. S1).

## Supplementary Materials

### Materials and Methods

#### Identification of NLR-IDs from plant proteomes

We annotated 113,684 NLRs using NLRtracker (*42*) across 180 RefSeq plant proteomes, representing 180 species (*36*). We retained 938 proteins with the assigned simplified domain architecture “CNLO”, indicating CC-NLRs with at least one additional annotated domain besides the CC, NB-ARC and LRR regions. We excluded 194 proteins carrying domains annotated as “TRANSPOSON” by NLRtracker and a further 51 proteins whose additional domains were located exclusively within the annotated LRR regions. The remaining 693 CC-NLRs, each carrying at least one putative C-terminal integrated domain, constituted the initial NLR-ID dataset.

#### AlphaFold 3 modeling of NLR-ID oligomers

For AlphaFold 3 modeling, we extracted sequences spanning the N terminus to the end of the NB-ARC domain from the 693 candidate NLR-IDs. Four sequences containing ambiguous residues were excluded, and the remaining 689 were clustered at 95% sequence identity using CD-HIT v4.8.1 with the options -c 0.95 -n 5 (*43*), yielding 301 representative sequences. Five representatives (733–765 amino acids) exceeded the AlphaFold Server input size limit and were excluded, leaving 296 sequences for structural modeling. Each sequence was modeled as a homohexamer using AlphaFold 3 on the AlphaFold Server (*44*) with 50 oleic acid molecules to mimic membrane insertion (*7*) and structural templates enabled. Each receptor was modeled with three different random seeds, yielding 888 predictions. The helper NLR NbNRC2a, whose hexameric resistosome structure has been determined by cryo-electron microscopy (*7*), was modeled under the same conditions as a benchmark, bringing the total to 297 proteins and 891 predictions.

#### Structural ranking of the modeled receptors

We calculated six structural metrics previously described by Toghani et al. (*37*) for each AlphaFold 3 prediction: the interface predicted template modeling score (ipTM), the mean pairwise distance between protomer N termini (or the start of the MADA motif (*13*), if present) at the predicted resistosome apex (D_APEX_), the standard deviation of the angles between adjacent protomer centroids around the ring center (σ_θ ROT_), the radial dispersion of protomer centroids (S_PROTO_), calculated as the root-mean-square deviation of their distances from the ring center, the number of interprotomer contacts (Σ_CONTACTS_), and the interprotomer buried surface area (BSA_INTER-PROTO_). To account for variation across the three predictions, each metric was summarized as the mean ± 1.96 × SD / √3, using the lower bound for metrics where higher values were favorable and the upper bound where lower values were favorable. Each metric was ranked across the 297 proteins, with rank 1 representing the most favorable value. A composite ranking score was calculated as 0.70 × ipTM rank + 0.30 × D_APEX_ rank, with ties resolved by ipTM rank. The remaining four metrics were reported in table S1 but did not contribute to the composite ranking. Members of the Pii-2, NRC-S, and Pia-2/MIC1 sensor NLR clades were identified based on their phylogenetic placement relative to characterized sensor NLRs. NbNRC2a ranked 18th, and 34 candidates, including the nine highest-ranked NLR-IDs, were selected for functional screening.

#### Phylogenetic analyses

The NB-ARC domains of the 296 modeled NLR-ID candidates were extracted based on NLRtracker annotations (*42*) and aligned using MAFFT v7.526 with the options --localpair --maxiterate 1000 (*45*). The alignment was trimmed using ClipKIT v2.4.1 in gappy mode with a gap threshold of 0.9 (*46*). A maximum-likelihood phylogeny was inferred using IQ-TREE v2.3.6 with ModelFinder and 1,000 ultrafast bootstrap replicates (*47–49*). The tree was midpoint-rooted using Biopython v1.88 (*50*), and Fig. 2A and fig. S2 were drawn from it with R and the ggtree package (*51*).

To place the SOLO1 clade among monocot plant NLRs, NLRs were collected from 22 monocot genome assemblies, 17 Poaceae as the ingroup and five further monocots as outgroups (*Ananas comosus*, Poales; *Elaeis guineensis*, Arecales; *Musa acuminata*, Zingiberales; *Dioscorea rotundata*, Dioscoreales; *Asparagus officinalis*, Asparagales), from the same NLRtracker dataset (*36*). Only records designated Status = NLR were retained, giving 16,723 NB-ARC sequences from 15,828 NLRs, and multiple NB-ARC domains from the same protein were treated as separate records. These were merged with 487 NB-ARC sequences from the experimentally validated RefPlantNLR collection (*42*), and sequences of 250 to 400 amino acids in length were retained from the merged set of 17,210, giving 14,364 sequences. The sequences were aligned with FAMSA v2.4.1 using the option -refine_mode on (*52*), trimmed with ClipKIT v2.4.1 in gappy mode with a gap threshold of 0.9 (*46*), and used to infer a maximum-likelihood phylogeny with VeryFastTree v4.0.5 (*53*). N-terminal domain classes were assigned from the NLRtracker domain-architecture label: a sequence was assigned to the CC_R_-NLR, TIR-NLR, or CC-NLR class when its label contained exactly one of R, T, or C, and CC-NLRs whose label also contained O were classified as carrying an integrated domain. Receptors carrying DDE endonuclease or zf-BED integrated domains were identified from the NLRtracker annotations. The phylogeny was rooted on the CC_R_-NLR/TIR-NLR outgroup clade and visualized with ggtree (*51*), displaying N-terminal domain classes on the inner ring and the SOLO1 clade together with DDE- and BED-containing receptors on the outer ring. The major integration clades MIC1, MIC2 (DDE-enriched), and MIC3 (zf-BED-enriched) were also visualized (*54*).

The SOLO1 clade (136 sequences) was defined on this phylogeny. We excluded the RefPlantNLR entry Yr-10. Although Yr-10 was initially reported as a CC-NLR (*Yr10CG*) (*55*), subsequent studies showed that the true *Yr10* gene encodes the closely linked non-NLR protein YrNAM (*56*, *57*). From the remaining 135 SOLO1 homologs, removing 37 splicing variants and 12 sequences shorter than 800 amino acids left 86 full-length sequences. These were aligned with MAFFT v7.526 using the options --localpair --maxiterate 1000 (*45*), trimmed with ClipKIT v2.4.1 in gappy mode with a gap threshold of 0.9 (*46*), and used to infer a maximum-likelihood phylogeny with IQ-TREE v3.0.1 using ModelFinder and 1,000 ultrafast bootstrap replicates (*47–49*). The tree was midpoint-rooted for display in figs. S5A and S6. We drew fig. S5A with R and the ggtree package (*51*), and fig. S6 with iTOL v6 (*58*). The same trimmed alignment is displayed alongside the phylogeny in fig. S6. The CC and NB-ARC regions of each homolog were measured from its NLRtracker annotation, and the LRR and C-terminal regions on the untrimmed MAFFT alignment, relative to the *Aegilops tauschii* receptor XP_020170543.1, between positions 510 and 833 and after position 833, respectively. Species were resolved against the NCBI taxonomy with TaxonKit v0.20.0 (*59*) and assigned to the PACMAD clade or to the Triticodae, Poodae or remaining BOP lineages.

#### Structural modeling of SOLO1 homologs

Five representative SOLO1 homologs, carrying HMA, PB1, Nudix, or DUF761 integrated domains, were modeled as monomers with AlphaFold 3 on the AlphaFold Server from their full-length sequences, using a single seed and without oleic acid. Predicted structures were visualized with UCSF ChimeraX (*41*), and predicted aligned error (PAE) plots were generated from the AlphaFold 3 output.

#### Plant material and growth conditions

Wild-type *Nicotiana benthamiana* plants were grown in Levington F2 compost in a glasshouse maintained at 24°C during the day and 22°C at night, with 45–65% relative humidity. Supplemental lighting was provided as needed. Fully expanded leaves from four- to five-week-old plants were used for transient expression and PVX infection assays.

#### Plasmid construction

The plasmids and expression constructs used in this study are listed in table S8, together with their vector backbones, tags, and relevant sequence information. Coding sequences of the screened NLR-IDs were synthesized by GENEWIZ. For Golden Gate cloning, sequences were domesticated to remove internal *Bsa*I and *Bpi*I sites or codon-optimized, as indicated in table S8. The MHD motif of each screened receptor was located with NLRexpress (*60*) to design aspartate-to-valine (DV) variants. To design the N-terminal α1-helix EEE variants, full-length AetSOLO1 was aligned in MAFFT v7.526 (*45*) with NbNRC4c, the *N. benthamiana* NRC4 sequence in RefPlantNLR (*42*). Positions L12, L16, and I20, corresponding to L9, L13, and L17 of the NRC4 MADA motif (*13*), were substituted with glutamate (fig. S9A). These MHD and EEE substitutions were introduced by GENEWIZ. Chimeric receptors were constructed by replacing the C-terminal part of the AetSOLO1 DUF761-containing region with the GFP-binding Enhancer nanobody or rice HIPP43 at the junctions shown in fig. S8.

#### Agrobacterium-mediated transient expression

Transient expression in *N. benthamiana* was performed by leaf agroinfiltration as previously described (*14*). *Agrobacterium tumefaciens* GV3101 pMP90 strains carrying the relevant binary expression vectors were inoculated from glycerol stocks into LB medium with appropriate antibiotics and grown overnight at 28 °C. Bacteria were harvested by centrifugation at 4,000 × g for 5 min at room temperature, washed once, and resuspended in infiltration buffer (10 mM MgCl_2_, 10 mM MES-KOH, pH 5.6, and 150 µM acetosyringone) at the optical density at 600 nm (OD_600_) required for each construct. For cell-death assays, suspensions were infiltrated individually or combined for coexpression at a final OD₆₀₀ of 0.3 per construct.

#### Cell death assays and scoring

Cell death phenotypes were assessed and photographed 4 days after agroinfiltration. Cell death was scored visually on a scale from 0 to 7, where 0 indicates no visible symptoms and 7 indicates confluent necrosis across the infiltrated area (*61*). All scores are given in tables S2 and S4. Cell death scores were compared between conditions with two-sided Mann-Whitney U tests (asymptotic, tie-corrected, with continuity correction), pooling observations across experiment dates; the test statistics and *P* values are given in tables S3 and S5. Tests were performed with SciPy v1.15.3.

#### Potato virus X infection assay and statistical analysis

PVX vectors expressing GFP or mCherry from a duplicated viral coat protein subgenomic promoter were used for infection assays (*14*). Leaves of four- to five-week-old *N. benthamiana* plants were co-infiltrated with *Agrobacterium* suspensions carrying these PVX vectors and the indicated receptor constructs or an empty vector. The tested receptors included SOLO1^Enh^, SOLO1^WT^, SOLO1^HIPP43^, the engineered Pikm-1^Enh^/Pikm-2 pair, and Rx. *Agrobacterium* suspensions carrying receptor constructs or an empty vector were infiltrated at an OD_600_ of 0.5, whereas those carrying PVX vectors were infiltrated at an OD_600_ of 0.001. Each treatment was infiltrated into a separate sector of the same leaf, with a buffer-infiltrated sector serving as an additional control. Two leaves from each of two plants were used in each of three independent experiments. At 3 days post inoculation (dpi), infiltrated leaf sectors were imaged using excitation wavelengths of 460 nm for GFP and 535 nm for mCherry. Mean fluorescence intensity per square centimeter of each sector was quantified using Fiji (ImageJ) as a proxy for viral accumulation. GFP and mCherry data were analyzed separately using two-sided Wilcoxon signed-rank tests with measurements paired by leaf and pooled across the three independent experiments. For each virus, *P* values for all 21 pairwise comparisons among the seven treatments were adjusted using the Holm method, and compact letter displays were generated at a family-wise α of 0.05. Individual measurements are provided in table S6, and descriptive statistics, test statistics, and unadjusted and adjusted *P* values are provided in table S7. Statistical analyses were performed using SciPy v1.15.3 and statsmodels v0.15.0.

#### Use of AI-assisted technologies

Claude Opus 5 (Anthropic), GPT-5.6 Sol (OpenAI), and Gemini Neon (Google) were used to assist with the development of the analysis code deposited in the accompanying repository and with editing of the manuscript text. All AI-assisted output was reviewed and verified by the authors.

---

**Fig. S1.**
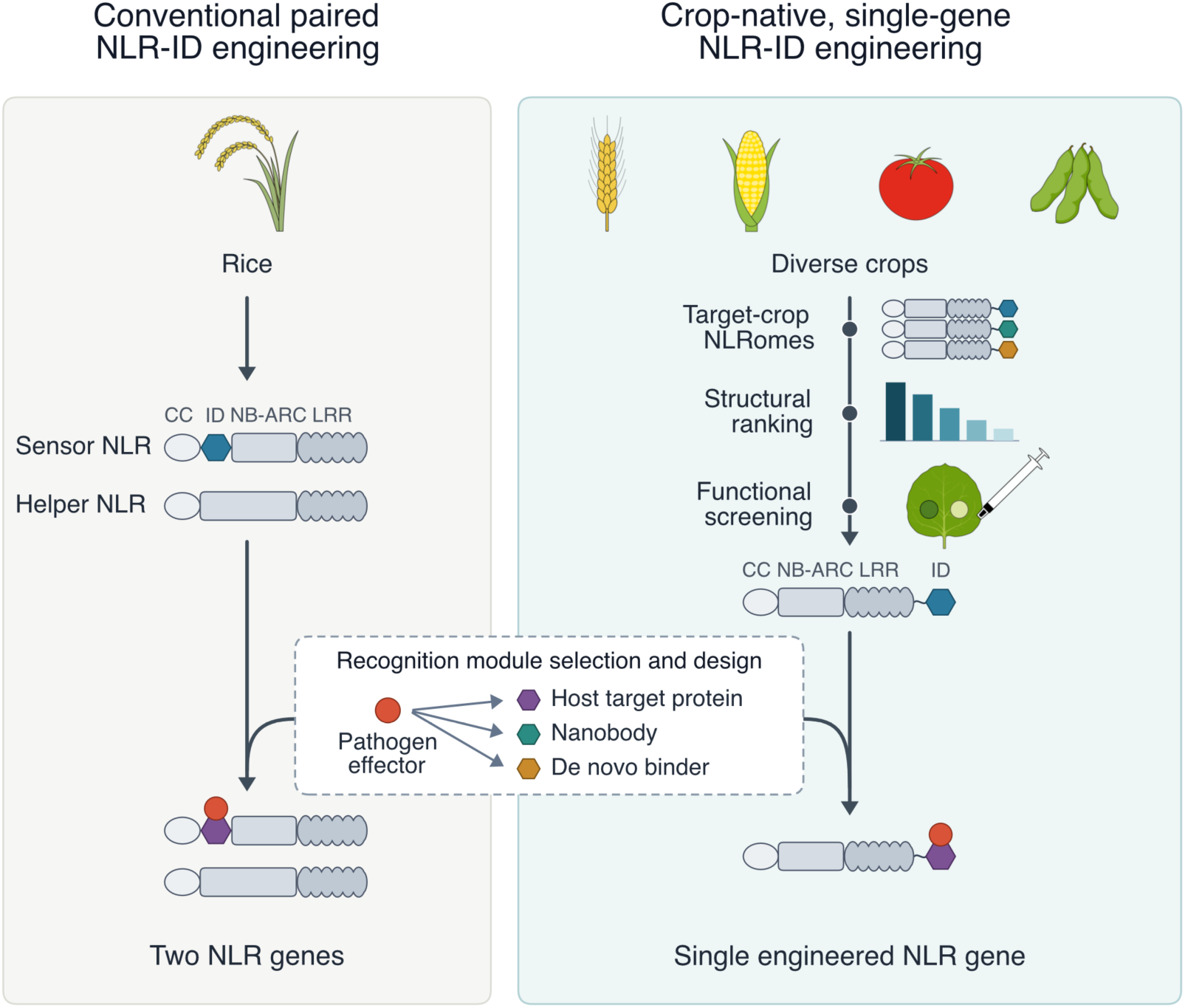
Proposed framework for crop-native, single-gene receptor engineering. Schematic comparison of conventional paired NLR-ID engineering and a proposed single-gene strategy using crop-native NLR-ID scaffolds. In paired systems such as Pik, functionality of engineered sensor NLRs requires a helper NLR, potentially necessitating the introduction of both genes into a different crop. In the proposed strategy, structure-guided ranking and functional screening of the target crop’s NLRome identify candidate NLR-ID scaffolds with cell-death-inducing potential. Their C-terminal regions could then be modified to incorporate recognition modules, including host target-derived domains, nanobodies, or computationally designed binders. Both the receptor scaffold and the recognition module could be derived from the crop’s own breeding gene pool.

**Fig. S2.**
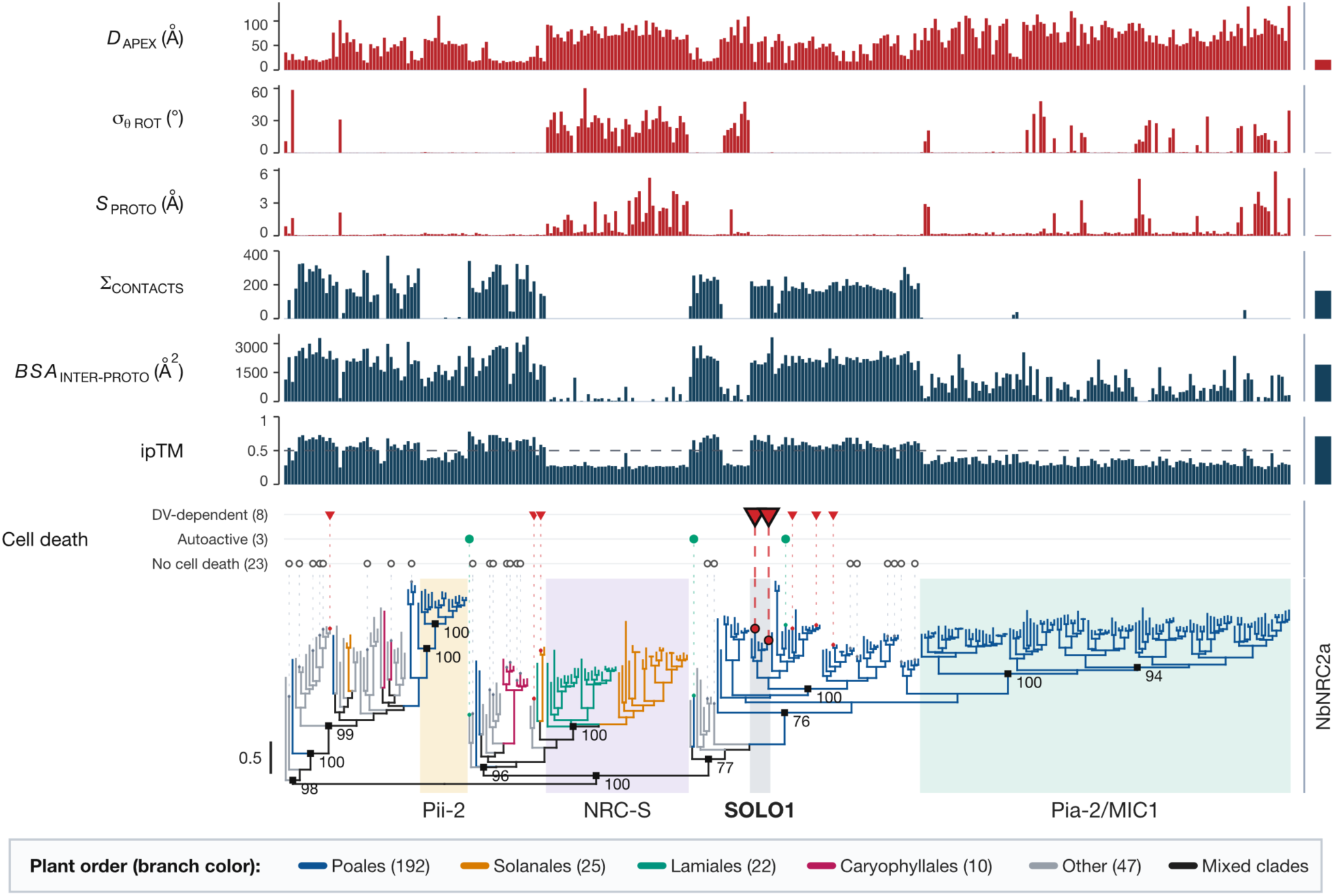
Structural metrics across the phylogeny of AlphaFold 3-modeled NLR-IDs. Six structural metrics described by Toghani et al. (*37*) are shown alongside the midpoint-rooted maximum-likelihood phylogeny inferred from the NB-ARC domains of 296 modeled NLR-IDs (Fig. 2A): mean pairwise distance between protomer N termini at the predicted resistosome apex (D_APEX_), protomer rotational dispersion (σ_θ ROT_), radial dispersion of protomer centroids (S_PROTO_), interprotomer contact number (Σ_CONTACTS_), interprotomer buried surface area (BSA_INTER-PROTO_), and interface predicted template modeling score (ipTM). Structural metrics were summarized across three AlphaFold 3 predictions as described in Materials and Methods. Navy tracks indicate metrics for which higher values are favorable, whereas red tracks indicate metrics for which lower values are favorable. The Pii-2, NRC-S, SOLO1, and Pia-2/MIC1 clades are highlighted. NbNRC2a was scored using the same procedure and is shown as a separate column to the right of the phylogeny. Symbols indicate DV-dependent, autoactive, or no-cell-death phenotypes among the 34 screened candidates. Only ipTM and D_APEX_ contributed to the composite structural ranking (Fig. 1B); the other metrics are shown for comparison. Selected branch-support values are shown. All metrics are given in table S1.

**Fig. S3.**
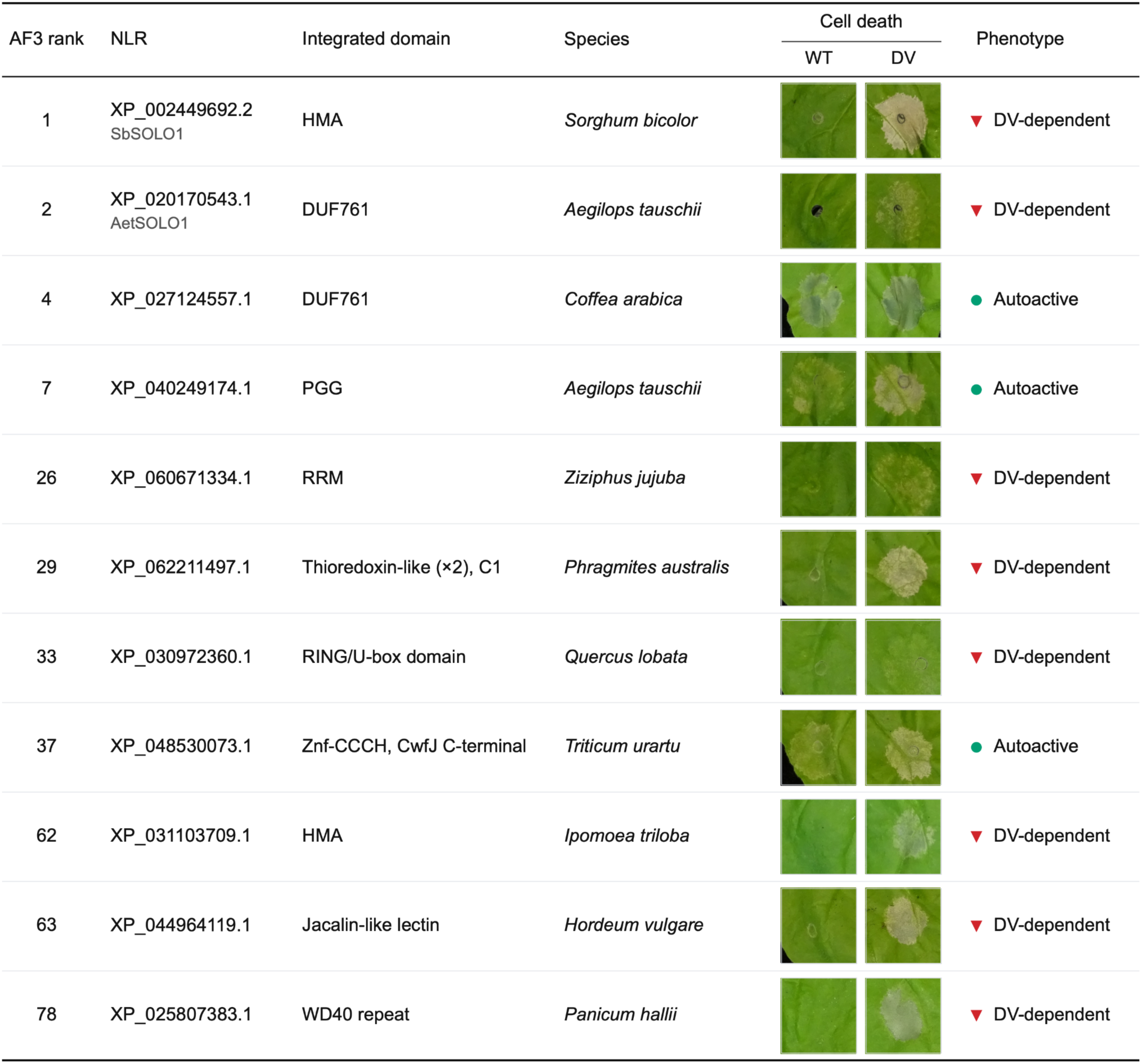
Cell-death-inducing NLR-IDs identified in the functional screen. AlphaFold 3 rank, protein accession, annotated integrated domain, source species, representative cell-death phenotypes, and phenotype classification for the 11 cell-death-inducing candidates among the 34 tested NLR-IDs (Fig. 2A). Wild-type (WT) receptors and their MHD-motif aspartate-to-valine (DV) variants were transiently expressed in *Nicotiana benthamiana*, and representative infiltration sites were photographed 4 days after agroinfiltration. Candidates were classified as DV-dependent when cell death was observed only with the DV variant, or autoactive when cell death was also triggered by the WT receptor. Ranks correspond to the composite structural ranking in Fig. 1B. Phenotype classifications for all 34 screened candidates, including the 23 that did not trigger visible cell death, are provided in table S1.

**Fig. S4.**
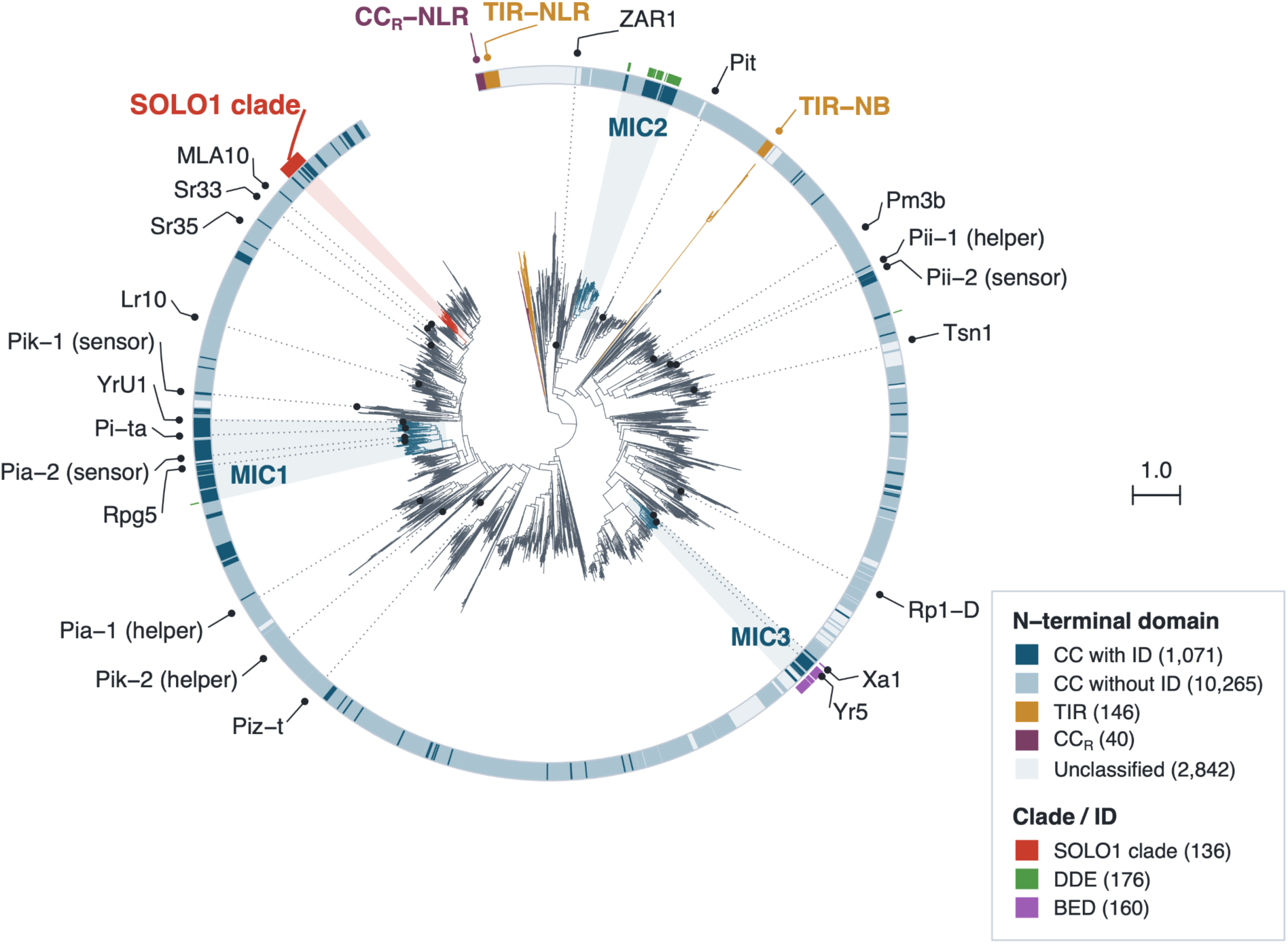
SOLO1 is phylogenetically distinct from previously characterized sensor NLR clades. Maximum-likelihood phylogeny inferred from 14,364 NB-ARC domain sequences derived from NLRs annotated in 22 monocot genomes (17 Poaceae and five representatives from other monocot lineages) and the RefPlantNLR reference collection (*42*), rooted on the CC_R_-NLR and TIR-NLR clades. The inner ring indicates N-terminal domain architectures (CC with or without an integrated domain [ID], TIR, CC_R_, or unclassified when domain annotations are missing or ambiguous), and the outer ring marks the SOLO1 clade and receptors carrying DDE or BED IDs. Shaded clades highlight SOLO1 and the major integration clades MIC1, MIC2, and MIC3 (*54*), and the monocot TIR-NB clade is also labeled. Selected characterized NLRs, including the Pik, Pii, and Pia sensor–helper pairs, are labeled with dotted lines indicating their tip positions.

**Fig. S5.**
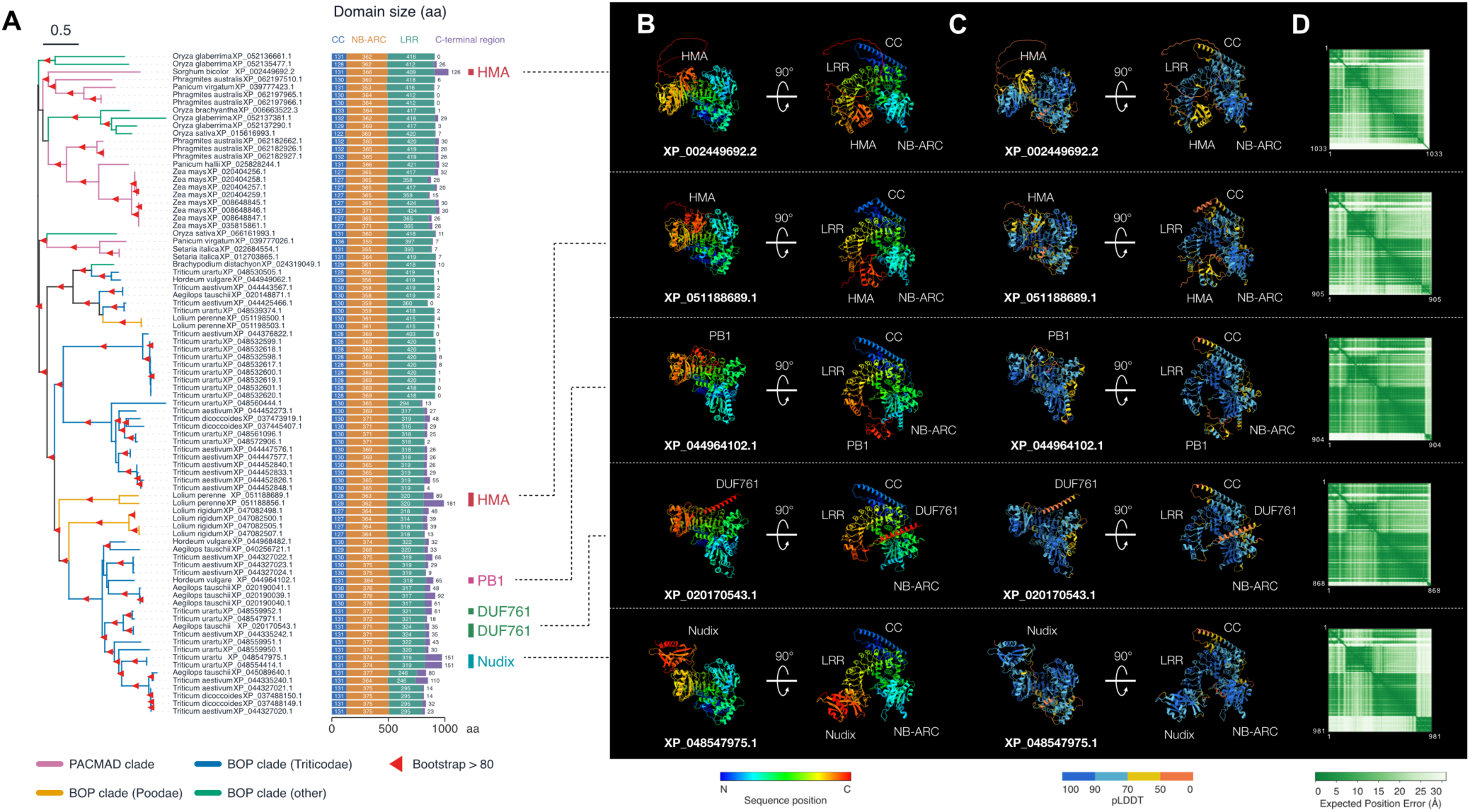
Phylogenetic and structural diversity of SOLO1 homologs. **(A)** Maximum-likelihood phylogeny of 86 full-length SOLO1 homologs shown alongside the lengths of their CC, NB-ARC, LRR, and C-terminal regions. The CC and NB-ARC domain lengths were obtained from NLRtracker annotations (*42*), whereas the LRR and C-terminal region lengths were determined from the untrimmed alignment using AetSOLO1 (*Aegilops tauschii*, XP_020170543.1) as a reference. Numbers to the right of the bars indicate C-terminal region lengths. Branch colors indicate the PACMAD, BOP/Triticodae, BOP/Poodae, and other BOP grass lineages. Red triangles indicate ultrafast bootstrap support above 80. Homologs carrying HMA, PB1, DUF761, and Nudix integrated domains (IDs) are indicated. Dashed lines connect the five homologs modeled in (B) to (D) to their positions on the phylogeny. **(B and C)** AlphaFold 3-predicted monomer structures of five representative SOLO1 homologs, colored by sequence position (B) or prediction confidence (C). Structures are colored from the N terminus (blue) to the C terminus (red) in (B) and by predicted local distance difference test (pLDDT) confidence, from high (blue) to low (orange), in (C). **(D)** Predicted aligned error (PAE) plots for the corresponding models.

**Fig. S6.**
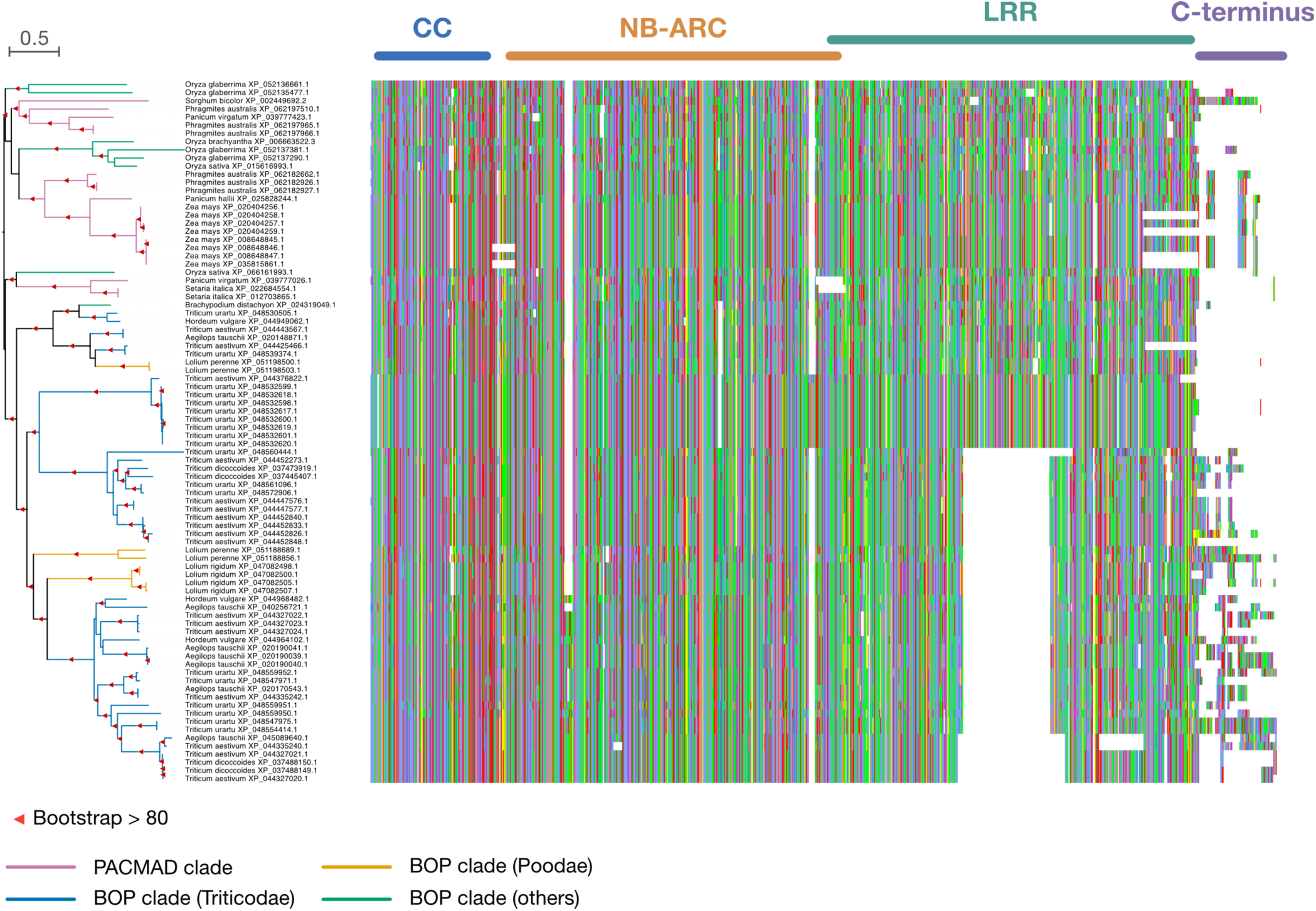
Multiple-sequence alignment of SOLO1 homologs. Multiple-sequence alignment of 86 SOLO1 homologs, trimmed with ClipKIT (*46*) and displayed alongside the maximum-likelihood phylogeny shown in fig. S5A. The alignment is identical to that used for phylogenetic inference. Approximate CC, NB-ARC, and LRR regions are indicated based on NLRtracker annotations (*42*), together with the C-terminal region. Residues are colored by amino acid type, and gaps are shown in white. Branch colors indicate the major grass lineages as in fig. S5A, and red triangles mark ultrafast bootstrap support above 80.

**Fig. S7.**
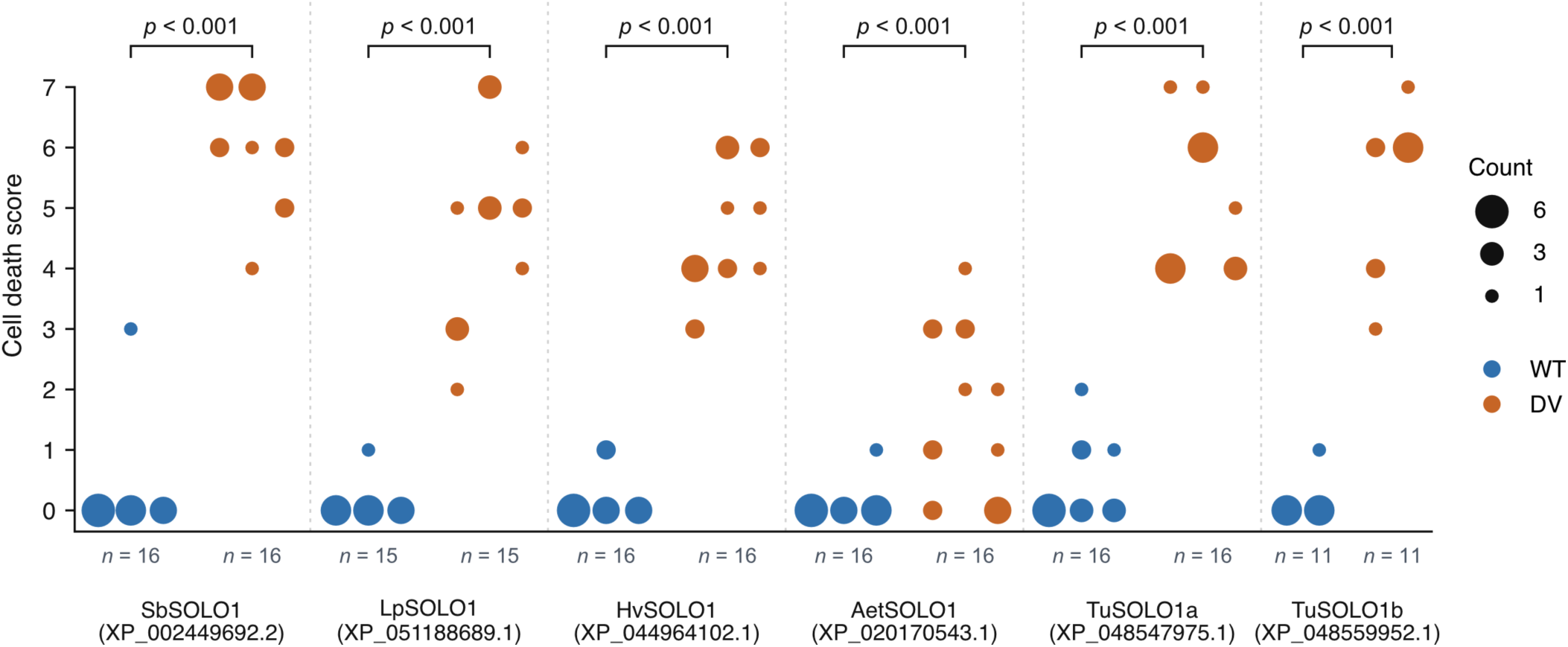
Tested SOLO1 homologs retain DV-dependent cell-death activity. Cell-death scores following transient expression of wild-type (WT) and MHD-motif aspartate-to-valine (DV) variants of six SOLO1 homologs in *N. benthamiana*. Scores were recorded 4 days after agroinfiltration on a scale from 0 to 7, where 0 indicates no visible symptoms and 7 indicates confluent necrosis across the infiltrated area. For each receptor, results from independent experiments performed on different batches of plants are shown separately, with total sample sizes (*n*) indicated below each condition. Point size indicates the number of samples with each score. WT and DV were compared using two-sided Mann–Whitney U tests, pooling observations across experiments (table S3). Individual scores are given in table S2.

**Fig. S8.**
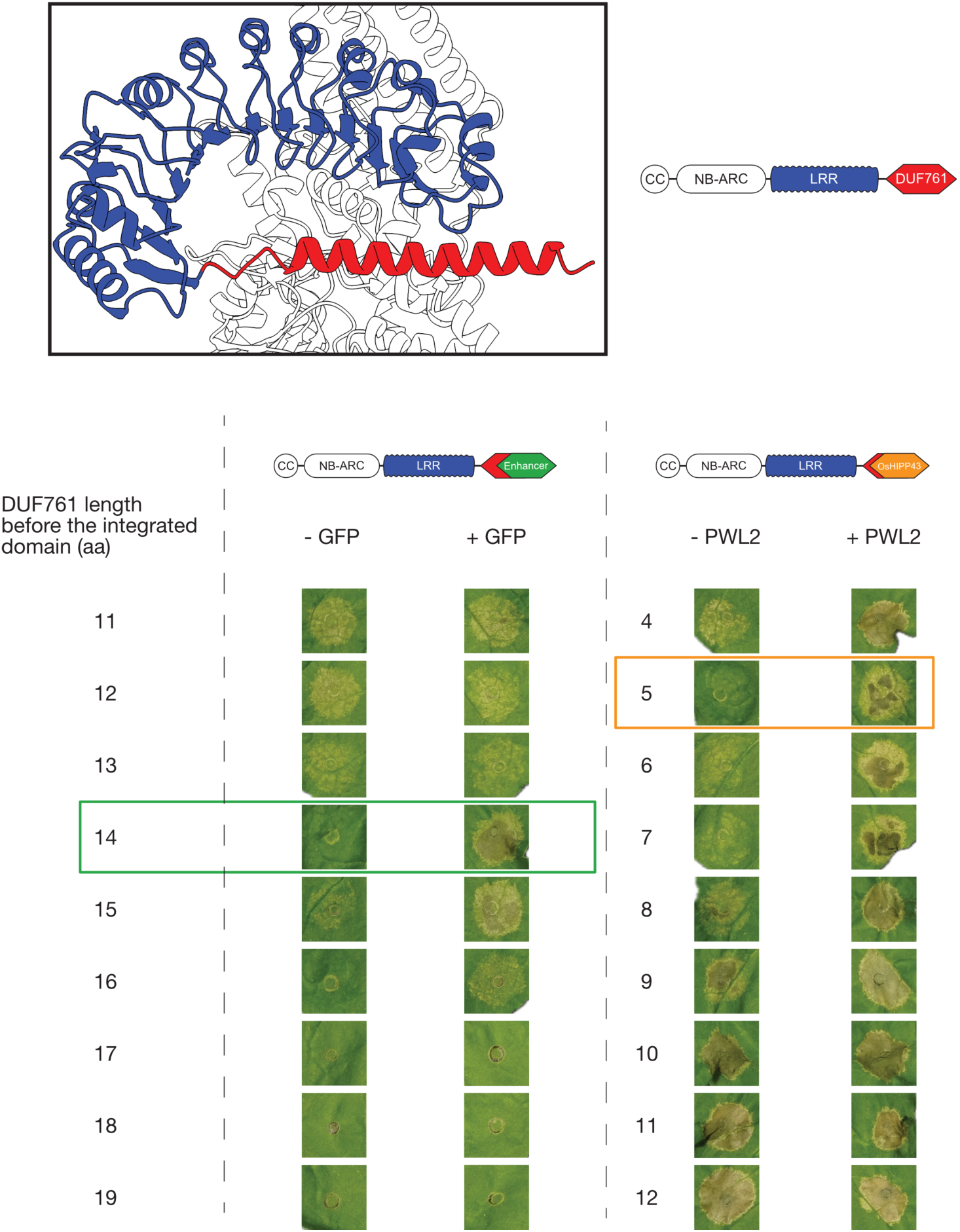
Optimization of C-terminal replacement junctions in AetSOLO1. Top, predicted position of the native DUF761-containing C-terminal region relative to the LRR domain. The LRR domain is blue and the DUF761-containing C-terminal region red. Bottom, representative cell-death phenotypes for AetSOLO1 variants in which the C-terminal part of the DUF761 region was replaced with the GFP-binding Enhancer nanobody or rice HIPP43 at the indicated junctions. Junction numbers indicate the number of native DUF761 residues retained before the introduced recognition module. Each variant was expressed in the absence (−) or presence (+) of its cognate ligand, GFP or PWL2. Variants that triggered cell death in the absence of a ligand were considered autoactive. Leaves were photographed 4 days after agroinfiltration. Green and orange boxes indicate the selected junctions for SOLO1^Enh^ and SOLO1^HIPP43^, respectively.

**Fig. S9.**
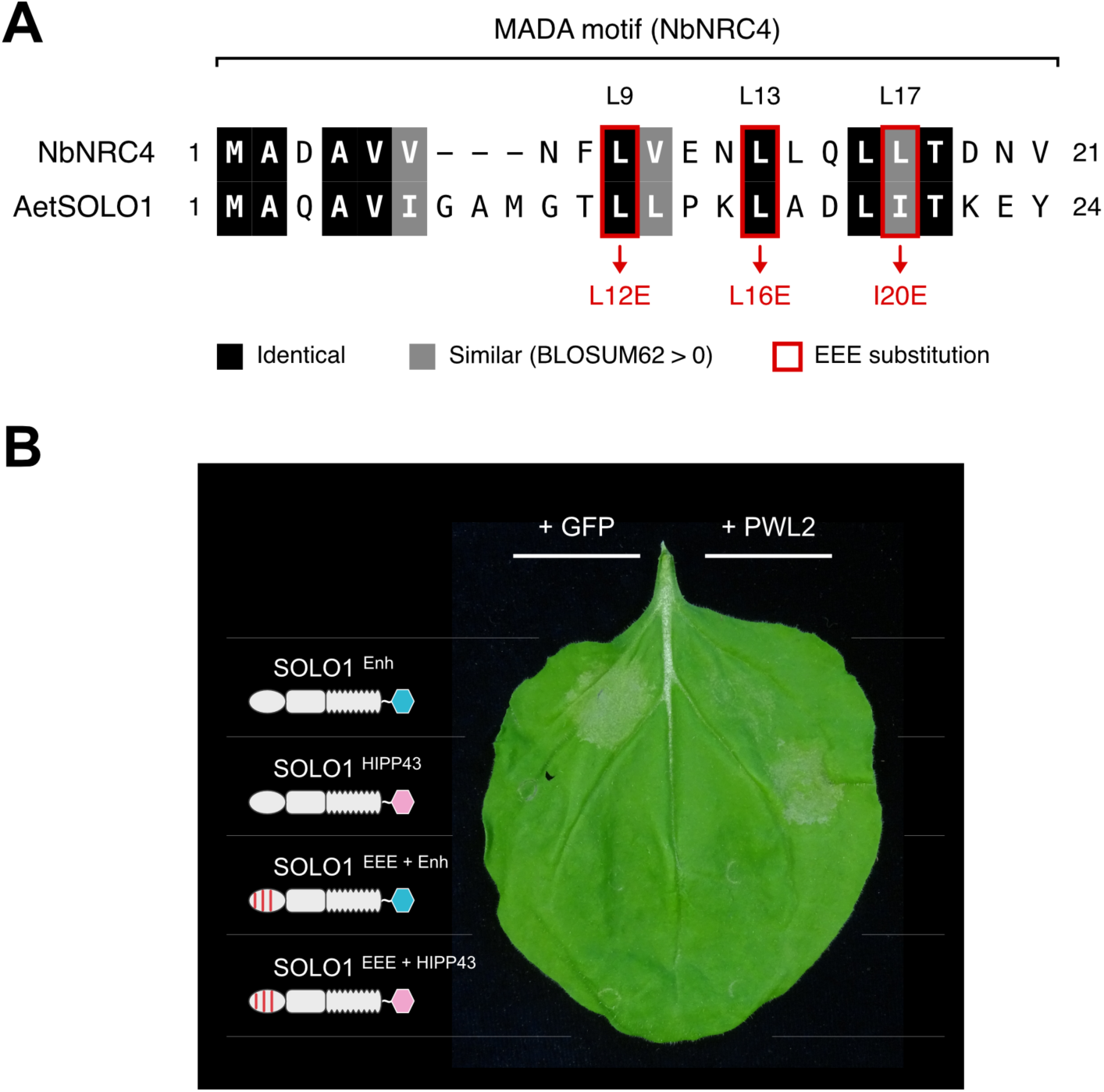
N-terminal α1-helix substitutions abolish ligand-dependent cell death in engineered SOLO1 receptors. **(A)** Sequence alignment of the N-terminal MADA motif of *N. benthamiana* NRC4 (NbNRC4c in RefPlantNLR; residues 1–21) (*13*) and AetSOLO1 (XP_020170543.1; residues 1–24), extracted from a full-length alignment generated with MAFFT (*45*). Identical residues are shaded in black and similar residues (BLOSUM62 > 0) in gray; red boxes indicate the three conserved hydrophobic positions corresponding to NbNRC4 L9, L13, and L17 that were substituted with glutamate (L12E, L16E, and I20E) in the EEE variants. **(B)** Representative *N. benthamiana* leaf showing cell-death phenotypes following coexpression of SOLO1^Enh^, SOLO1^HIPP43^, or their EEE variants with GFP (left) or PWL2 (right). Leaves were photographed 4 days after agroinfiltration.

**Table S1. Structural metrics and composite ranking of AlphaFold 3-modeled NLR-IDs.** The table reports values for six structural metrics for 296 candidate NLR-IDs and the NbNRC2a benchmark, together with the two ranks used to calculate the composite score. Composite ranking scores were calculated as 0.70 × ipTM rank + 0.30 × D_APEX_ rank. The table also includes sensor-clade assignments, cell-death phenotype classifications for the 38 tested receptors, comprising the 34 screened candidates and four additional SOLO1 homologs, source species, genome assembly and protein accessions, and the regions used for AlphaFold 3 modeling.

**Table S2. Cell-death scores for wild-type and DV variants of six SOLO1 homologs.** Each row represents an infiltration site and includes the receptor accession, experimental condition (WT or DV), experiment date, and cell-death score on a scale from 0 to 7.

**Table S3. Statistical comparison of cell-death scores between wild-type and DV variants of SOLO1 homologs.** For each receptor, WT and DV variants were compared using a two-sided Mann–Whitney U test, pooling observations across the independent experiments.

**Table S4. Cell-death scores for engineered SOLO1 receptors and Pik pairs coexpressed with GFP or PWL2.** Each row represents an infiltration site and includes the receptor or receptor pair, coexpressed ligand (GFP or PWL2), experiment date, and cell-death score on a scale from 0 to 7.

**Table S5. Statistical comparison of cell-death scores for engineered receptors coexpressed with GFP or PWL2.** For each receptor or receptor pair, cell-death scores under the two ligand conditions were compared using a two-sided Mann–Whitney U test, pooling observations across the independent experiments.

**Table S6. Mean fluorescence intensity per square centimeter in the potato virus X infection assays.** Individual fluorescence measurements for PVX-GFP and PVX-mCherry at 3 dpi are shown for four leaves in each of three independent experiments.

**Table S7. Statistical analysis of fluorescence intensity measurements in potato virus X infection assays.** GFP and mCherry data were analyzed separately using two-sided Wilcoxon signed-rank tests with measurements paired by leaf. *P* values for all 21 pairwise comparisons within each dataset were adjusted using the Holm method (family-wise α = 0.05).

**Table S8. Plasmids used in this study.**

## Acknowledgments

We thank Mark Banfield for sharing plasmids and members of the Kamoun group for helpful discussions. We are grateful to the SynBio and Media Kitchen teams at The Sainsbury Laboratory for technical support and to Yoko Sugihara for the plant illustrations.

## Author contributions

Conceptualization: A.T., S.K., and Y.S.; Methodology: A.P., A.T., J.M.A., M.Y., Y.S., and Y.X.; Software: A.T. and Y.S.; Formal analysis: A.P., A.T., J.M.A., and Y.S.; Investigation: A.P., A.T., B.-J.C., D.L., J.M.A., and Y.S.; Resources: M.Y. and Y.X.; Data curation: A.T. and Y.S.; Writing – original draft: A.P., J.M.A., S.K., and Y.S.; Writing – review & editing: A.P., A.T., D.L., J.M.A., S.K., Y.S., and Y.X.; Visualization: A.T., J.M.A., and Y.S.; Supervision: S.K. and Y.S.; Project administration: S.K. and Y.S.; Funding acquisition: S.K.

## Data and materials availability

The commands, processed input datasets, and output files are available in the GitHub repository (https://github.com/YuSugihara/SOLO1). The AlphaFold 3 models generated in this study are deposited at Zenodo (https://doi.org/10.5281/zenodo.24540207). An interactive web atlas of the AlphaFold 3 models, structural rankings, phylogeny, and screening results is available online (https://yusugihara.github.io/SOLO1-atlas/).

